# DART Reveals Reproducible Associations Across Discordant Parkinson’s Disease Proteomics Studies

**DOI:** 10.64898/2026.12.17.774723

**Authors:** Peter Cimermancic, Dejan Stepec, Aljaz Potocnik, Yelena Bronevetsky, Cássia Maués Cuóco, Jacqueline M. Leung, Domen Zafred, Charles C. Kim, Max Burq

## Abstract

Multi-omic studies of complex diseases frequently report discordant molecular signatures, hampering the identification of reproducible biomarkers and disease mechanisms. Comparing lists of statistically significant findings can underestimate cross-study concordance when consistent but modest effects fail to reach significance in individual underpowered cohorts. Here, we introduce Directional Agreement and Replication Testing (DART), a replication-aware framework that identifies molecular associations with consistent directional changes across studies. It estimates false discovery rate by measuring consistent differential hits when disease labels are shuffled without requiring harmonization of measurements or normalization of effect sizes.

We applied DART to 14 publicly available Parkinson’s disease (PD) proteomics studies comprising approximately 1,100 individuals organized into 24 PD versus control strata across cerebrospinal fluid, urine, urinary extracellular vesicles, tears, and five brain regions. Using a common differential abundance framework, we analyzed the 24 strata and compared the intersection of study-level findings with replication-aware results. Of 1,709 proteins significant at Benjamini–Hochberg FDR ≤ 0.05 in at least one individual analysis, 1,683 were significant in exactly one study, 25 in two studies, and one in three studies. In contrast, DART identified 127 proteins that changed in the same direction in at least four strata (empirical FDR = 0.027); of these, 54 were supported by two distinct studies, 38 by three, and 20 by four to six. The replicated associations were enriched for reduced neurosecretory proteins and increased lysosomal proteins in biofluids, alongside reduced mitochondrial translation and metabolic proteins in brain tissue.

These findings demonstrate that conventional significance thresholds can obscure cross-study concordance in heterogeneous proteomics datasets. DART provides a complementary framework for prioritizing reproducible molecular associations across studies and validating their generalizability and disease specificity.

## Introduction

Studies of complex diseases often report discordant molecular signatures, making it difficult to distinguish robust biological associations from findings that depend on the study or analysis.^1^ This challenge is evident in Parkinson’s disease (PD), where proteomic studies across cerebrospinal fluid, urine, tears, and post-mortem brain have reported limited overlap in their findings.^2–9^ Despite numerous investigations, a consistent set of proteins associated with PD has remained elusive. As such, the extent to which studies are capturing genuinely different aspects of PD biology, or whether reproducible changes are being obscured by analytical limitations, is currently unclear.

Several factors may contribute to this discordance. PD is a heterogeneous disease,^10^ and studies can differ in sample size, patient selection, disease stage, clinical characteristics, and control-group design. Their objectives, sample types, and experimental and analytical methods may also vary. Such variation incorporates both genuine biological and technical heterogeneity, making direct comparisons difficult. A further source of discordance is how results are evaluated: each study typically tests proteins independently and applies a significance threshold to its own data. A protein with a consistent but modest disease-associated change may therefore reach significance in some studies but not others, even when its underlying effect is similar in magnitude. Comparing thresholded lists—or counting only proteins significant in multiple studies—can consequently provide a limited and potentially misleading measure of cross-study concordance due to compounding type II errors.^11^

Meta-analysis offers an established framework for combining evidence across studies,^12^ but its application to heterogeneous proteomics data presents challenges. Differences in sample types, measurement technologies, quantification strategies, and experimental designs can complicate the interpretation of pooled effect sizes. Moreover, conventional approaches focused on combining effect estimates do not directly address a complementary question: whether a protein exhibits a consistent direction of change across multiple analyses more often than expected by chance. A replication-aware framework can address this question without requiring direct harmonization of protein abundance measurements or assuming that effect sizes are equivalent across studies.

Here, we introduce Directional Agreement and Replication Testing (DART), a replication-aware framework for identifying molecular associations with consistent directional changes across studies. Using permutation-based empirical FDR, DART tests directional reproducibility across heterogeneous datasets under a study-preserving null. We applied DART to 14 publicly available PD proteomics studies with usable processed matrices, spanning approximately 1,100 participants across biofluids, extracellular vesicles, and brain regions (Figure 1A). By analyzing all 24 strata under a uniform differential abundance framework and comparing thresholded intersections with permutation-calibrated replication—both across all strata and within fluid and brain compartments—we evaluate the extent to which cross-study concordance is masked by study-specific significance thresholds and highlight recurring proteomic patterns for future investigation.

**Figure 1.**
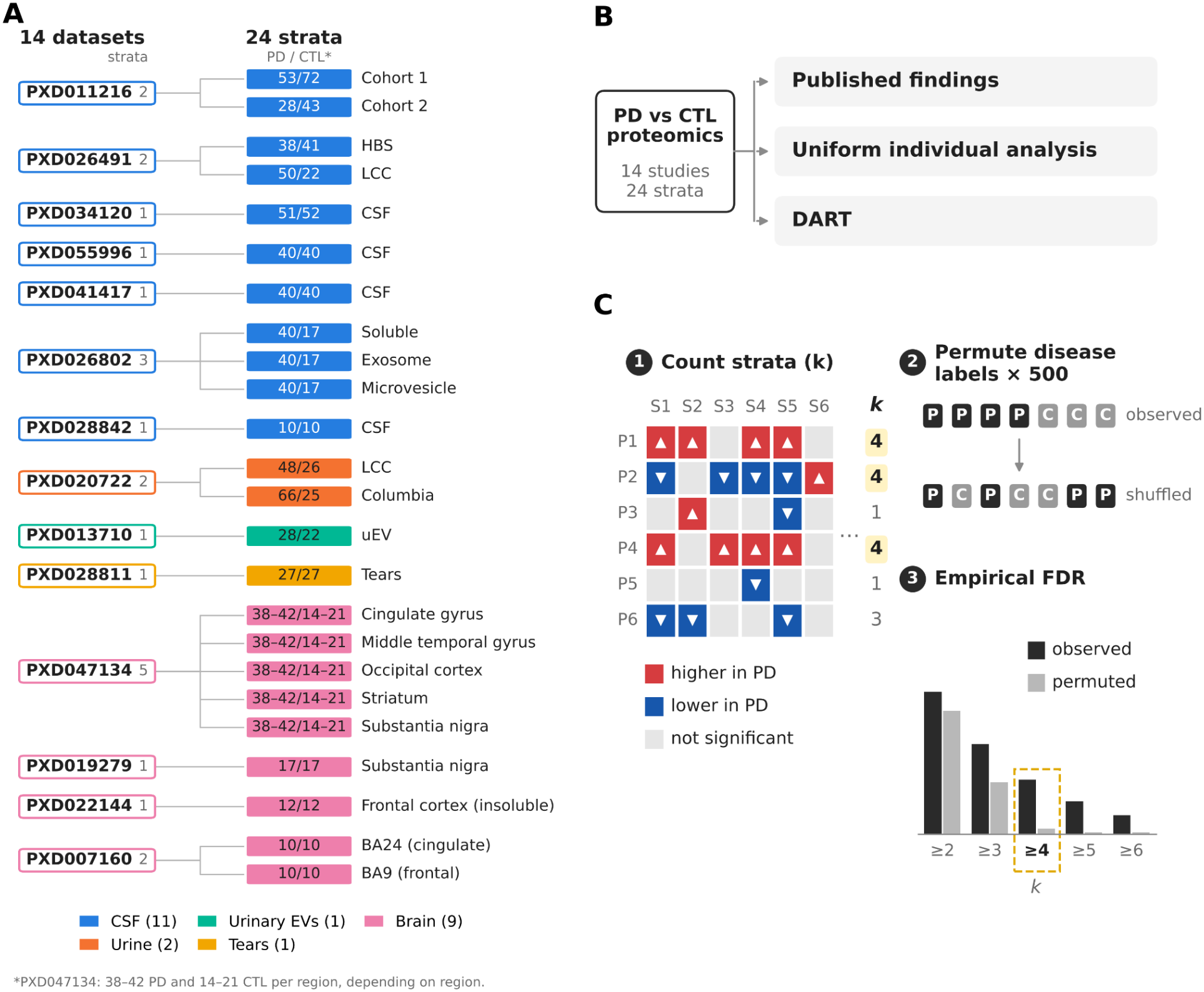
Study design and analysis approaches. (A) The 14 PD versus control (CTL) studies and the 24 strata analyzed, colored by sample type; numbers give PD/CTL participants per stratum (PXD047134: 38–42 PD and 14–21 CTL per region). (B) The three approaches applied to the same studies: published findings, uniform individual analysis and DART. (C) Schematic of DART (illustrative values). (1) Each stratum is tested separately, and k counts the strata in which a protein reaches p < 0.05 in its consensus direction. (2) Disease labels are permuted 500 times within each stratum, with strata from the same donors shuffled together, and step 1 is repeated for each permutation. (3) The empirical FDR at each k threshold is the mean number of proteins reaching it under permutation divided by the observed number; the replicated set uses the smallest k with FDR ≤ 0.05.

## Methods

### Study selection

We searched Tesorai Trove, a catalogue of public proteomics datasets derived from mass spectrometry proteomics repositories,^13^ for PD-related studies. Of approximately 60 studies identified, 31 included both PD and control participants. We retained studies with a processed per-sample protein matrix, a sample manifest linking samples to diagnosis, and at least 10 PD and 10 control participants. Fourteen studies met these criteria^5–9,14–22^ (Table 1). No plasma or serum dataset met these criteria. Each study was analyzed by stratum, defined as one sample type, sample fraction, brain region, or independent cohort within a study, giving 24 strata in total (Table 1; Figure 1A). Several studies therefore contributed more than one stratum, and strata from the same study may share donors.

**Table 1.** Datasets and strata analyzed.

| **Dataset** | **Sample** | **Platform** | **Strata** | **PD / CTL per stratum** | **Covariates** |
|---|---|---|---|---|---|
| PXD011216 | CSF | DIA | cohort 1, cohort 2 | 53/72, 28/43 | age, sex, site |
| PXD026491 | CSF | DIA | HBS, LCC | 38/41, 50/22 | age, sex; LCC also study centre |
| PXD034120 | CSF | DIA | CSF | 51/52 | age, sex, batch |
| PXD055996 | CSF | TMT | CSF | 40/40 | none |
| PXD041417 | CSF | TMT | CSF | 40/40 | TMT batch |
| PXD026802 | CSF | label-free (MS1) | soluble, exosome, microvesicle | 40/17 each | none |
| PXD028842 | CSF | label-free (MaxQuant) | CSF | 10/10 | sex |
| PXD020722 | Urine | DIA | LCC, Columbia | 48/26, 66/25 | age, sex |
| PXD013710 | Urinary EVs | spectral counting | UEV | 28/22 | none |
| PXD028811 | Tears | label-free (PEAKS Q) | tears | 27/27 | none |
| PXD047134 | Brain | label-free (LFQ) | cingulate, middle temporal, occipital, striatum, substantia nigra | 38–42 / 14–21 | age, sex |
| PXD019279 | Brain | label-free (LFQ) | substantia nigra | 17/17 | none |
| PXD022144 | Brain, insoluble | targeted PRM | frontal cortex | 12/12 | age, sex, PMI |
| PXD007160 | Brain | TMT | BA24, BA9 | 10/10 each | age, sex, TMT batch |

Controls were required to be healthy or free of neurological disease. Participants with multiple system atrophy (MSA), progressive supranuclear palsy (PSP), dementia with Lewy bodies (DLB), or Alzheimer’s disease (AD) were excluded, as were non-manifesting carriers of LRRK2 or GBA1 variants, including seven GBA1 carriers among the PXD020722 Columbia controls. PD participants carrying these variants were retained; thus, PD refers to all clinically diagnosed PD participants. Although most strata comprised healthy volunteers as controls, there were some exceptions: PXD028842 included symptomatic patients without neurological disease, PXD026802 controls were sampled during diagnostic work-up, and brain strata comprised post-mortem donors without known neurological disease. In PXD019279, cases with Lewy body pathology and neuronal loss were compared with donors exhibiting neither. For simplicity, we refer to all these comparator groups as controls throughout.

We excluded samples removed by the original study authors: in PXD026491, 15 Harvard Biomarkers Study (HBS) samples (13 because of red-blood-cell contamination) and 14 LRRK2 Cohort Consortium (LCC) samples (13 because of red-blood-cell contamination); in PXD020722, three LCC samples and seven Columbia samples. In PXD034120, we analyzed all 51 PD and 52 control participants using their trypsin-only runs. For five patients whose age differed between the run manifest and supplementary sample table, we used the age in the supplementary table; for example, patient 108 was listed as 6 years old in the run manifest and 60 years old elsewhere. In PXD019279, where clinical diagnosis was not recorded, we compared Lewy body cases with nigral neuronal loss against donors without Lewy bodies or neuronal loss.

Some strata included tissue or fluid from the same donors: five brain regions in PXD047134, three CSF fractions in PXD026802 (the CSF cohort of Rydbirk et al.^17^), and two cortical regions in PXD007160. To assess participant overlap between strata drawn from the same cohort or biobank, we compared participant identifiers where available and matched participants on diagnosis, sex, age (±1 year), genotype, and— for post-mortem tissue—post-mortem interval. We also reviewed the associated publications for reports of shared participants. Where participant-level metadata were unavailable, overlap was recorded as not testable. No individuals were confirmed to be shared across studies.

### Uniform differential analysis

Each stratum was analyzed separately (Figure 1B). Linear intensities were log2-transformed; matrices already on a log scale were used as provided. We retained proteins quantified in at least 50% of PD samples and at least 50% of control samples within the stratum, without imputation. Each protein group was assigned the first gene symbol in the authors’ annotation or, where no symbol was provided (PXD034120, PXD013710, and some entries in PXD028842), the gene symbol associated with its UniProt accession. When multiple rows mapped to the same gene, we retained the row with the most non-missing values; this selection was performed before testing. Gene symbols in the text and tables follow current UniProt nomenclature.^23^

Differential abundance was estimated using limma with empirical-Bayes moderation^24,25^ and the model log2 abundance ∼ group + covariates. Covariates were included when complete and not collinear: age, sex, site or study center, batch, and post-mortem interval (Table 1). For PXD013710, which reports spectral counts, we retained proteins with at least two counts in at least 50% of samples in either group and tested differential abundance using an edgeR quasi-likelihood negative-binomial model^26,27^ with trimmed mean of M-values (TMM) normalization^28^ and the design formula ∼group. Zero counts were retained. The same model was refitted in each permutation.

Genotype was not included as a covariate. After excluding non-manifesting carriers, LRRK2 and GBA1 variants occurred only among PD participants; for example, in each PXD047134 region, 20–21 PD participants and no controls carried GBA1 variants. Including genotype would therefore have restricted the comparison to non-carrier PD participants. As a sensitivity analysis, we refitted PXD026491 and PXD020722 after excluding PD participants carrying these variants. Mean age differed between PD and controls by up to 10.6 years in some strata. Age was included as a linear covariate when recorded; nine strata had no linkable age.

For the individual analyses, p-values within each stratum were adjusted using the Benjamini–Hochberg procedure,^29^ and proteins with an adjusted p-value < 0.05 were considered significant. For studies with more than one stratum (separate cohorts, CSF fractions, or brain regions), the significant proteins from all strata were combined into a single study-level list. A protein was therefore counted as significant in a study if it reached FDR ≤ 0.05 in any of that study’s strata. These study-level lists were used to count how many studies shared each protein and to compare studies pairwise.

#### Dopaminergic medication

Of the 14 datasets, only PXD026491 provided per-participant dopaminergic medication data, reported as levodopa-equivalent daily dose (LEDD, mg/day) in the supplementary demographic tables.^6^ After the original authors’ quality-control exclusions, LEDD was available for 80 of 88 PD participants (32 of 38 in HBS and 48 of 50 in LCC). PXD011216 included a binary medication field for only 8 of 81 PD participants and was not used. The remaining 12 studies reported no medication status, either at the participant level or for the cohort as a whole.

We therefore conducted a medication sensitivity analysis in PXD026491 only. HBS and LCC were pooled, with site (HBS or LCC study center) included as a covariate. All models were adjusted for age and sex; as in the main analysis, genotype was not included as a covariate. Controls without a recorded LEDD were assigned a value of zero, and PD participants without LEDD were excluded. We fitted four limma models:

1. PD versus controls (CTL) in the medication-complete samples;
2. the same comparison with LEDD, scaled per 100 mg/day, added as a covariate, so that the disease term estimates PD at zero dose versus CTL;
3. untreated PD participants (LEDD = 0; n = 13) versus CTL;
4. a within-PD dose–response model relating protein abundance to LEDD, with log2(1 + LEDD) used in a sensitivity analysis.

P-values were adjusted using the Benjamini–Hochberg procedure within each model. Because nearly all PD participants were treated, LEDD was largely collinear with diagnosis. Adjusting for LEDD reduces power, and the zero-dose comparison is based on few participants; we therefore assessed robustness primarily through effect sizes rather than the number of significant proteins. LEDD = 0 indicates treatment status at sampling and does not establish that a participant was drug-naive.

Medication effects could not be separated from disease effects in the other 12 studies or in the cross-dataset permutation analysis. Permuting diagnosis labels preserves the overall error rate for comparing PD as sampled—which largely includes treated participants—with controls, but cannot distinguish disease-related from treatment-related differences. A medication effect shared across studies could therefore replicate in the same way as a disease-associated effect. Post-mortem brain samples may likewise reflect long-term treatment, which was not recorded.

### Permutation-based cross-dataset FDR

For each stratum (s) and protein (g), we recorded whether the protein reached p < 0.05 and the sign of its log2 fold change (Figure 1C). For each threshold (k), the observed statistic (*O*_*k*_) was the number of proteins reaching p < 0.05 in at least (k) strata. We calculated two versions of this statistic: direction-agnostic and directional, with the latter requiring the same sign across at least (k) strata.

To construct the null distribution, we measured how many proteins were consistently differentially abundant across k strata under shuffled labels. We shuffled PD and control labels within each stratum 500 times, while keeping covariates attached to their samples.^30,31^ We refitted the corresponding differential abundance model (limma or edgeR) for each permutation. When the same donors contributed to multiple strata (the CSF fractions in PXD026802, brain regions in PXD047134, and cortical regions in PXD007160), we applied a single donor-level shuffle across all strata from that study to preserve within-donor correlation. Strata from the same donors could therefore each contribute to k; because they were permuted jointly, the null distribution reflects their correlation, but replication across such strata is not equivalent to replication across independent cohorts (see Concordance metrics and the sensitivity analysis in Supplementary Figure 4). Permutation (b) was aligned across strata, yielding null counts (*N*_*k*_ (*b*)).

We estimated empirical FDR as

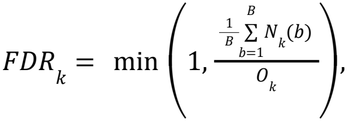

where (B = 500), and calculated an empirical p-value as

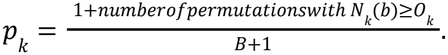

We performed this analysis across all 24 strata, the 15 fluid strata, and the nine brain strata. For each scope, the replicated set comprised the proteins reaching p < 0.05 in the same direction in at least k strata, where k was the smallest threshold with empirical FDR ≤ 0.05; the threshold was therefore chosen by the data rather than fixed in advance. This approach does not require intensity harmonization across platforms or assume equal effect sizes across studies.

### Concordance metrics

We summarized concordance between studies using (i) the number of study pairs sharing at least one protein significant in the same direction and (ii) the distribution of the number of studies in which each protein was significant. Each study was counted once, regardless of how many strata it contributed, so strata from the same donors (brain regions in PXD047134 and PXD007160, CSF fractions in PXD026802) could not corroborate one another in these metrics. In the uniform differential analyses, a protein counted as significant in a study if it passed Benjamini–Hochberg FDR ≤ 0.05. For the proteins replicated by DART, a protein was significant in a study if any of that study’s strata reached *p* < 0.05 in the protein’s consensus direction.

## Results

### Published PD vs CTL findings show little overlap

We first compared the PD-versus-control proteins reported in the original studies (Figure 1B; Supplementary Table S2), at the study level (all relevant strata results combined into a single significant feature list for each study), and irrespective of the direction of change. Nine of the 14 studies reported such proteins, while the other five studies included participants that could enable such a comparison but did not report it. Of the 99 total significant proteins named across the nine studies, only VGF and SCG2 were reported by three studies, with both lower in biofluids in PD compared to controls (VGF in CSF [two studies] and urine, and SCG2 in CSF in all three). Six proteins were reported by two of the nine studies. APOD, EPHA4, OMD, and CHGA were reported in the same direction in both studies: APOD was higher in PD in CSF and tears, OMD was higher in CSF in both studies, and EPHA4 and CHGA were lower in CSF in both studies. APOA2 was higher in PD urine and was also reported in tears, where its direction was not stated. CTSD was also identified in two studies, but in opposite directions: its relative abundance was higher in PD tears than in controls but lower in PD brain tissue. The remaining 91 proteins were only reported by one of the nine studies. Published findings therefore provide a discordant picture of PD-associated proteomic changes.

### Uniform reanalysis alone does not resolve the discordance

Five of the 14 studies included PD and control participants, but did not report this comparison. We performed this comparison for these five studies to identify potential proteins supported across studies. We also reanalyzed the other nine studies so that all 14 datasets were analyzed under a common statistical framework (edgeR or limma with empirical-Bayes moderation; see Methods), to reduce variance arising from the choice of analytical methods. Reanalyzing all 14 studies using a common statistical framework did not substantially improve agreement (Figures 2 and 3A). Of the 1,709 proteins reaching Benjamini–Hochberg FDR ≤ 0.05 in at least one study, 1,683 were significant in exactly one study, 25 in exactly two studies, and one protein (APOD; CSF, urine, and brain) in three studies (Supplementary Table S3). To assess overlap at the study-pair level, we considered all 91 possible pairs of the 14 datasets. Only 6 pairs shared at least one protein that was significant in both studies and changed in the same direction. Seven studies had no FDR-significant proteins, and significant findings were concentrated in a few studies, particularly the PXD047134 substantia nigra and cingulate gyrus strata and the PXD020722 Columbia urine cohort, which yielded 1,077, 489, and 189 significant proteins, respectively. These results indicate that applying a common analysis framework alone is insufficient to recover cross-study concordance.

**Figure 2.**
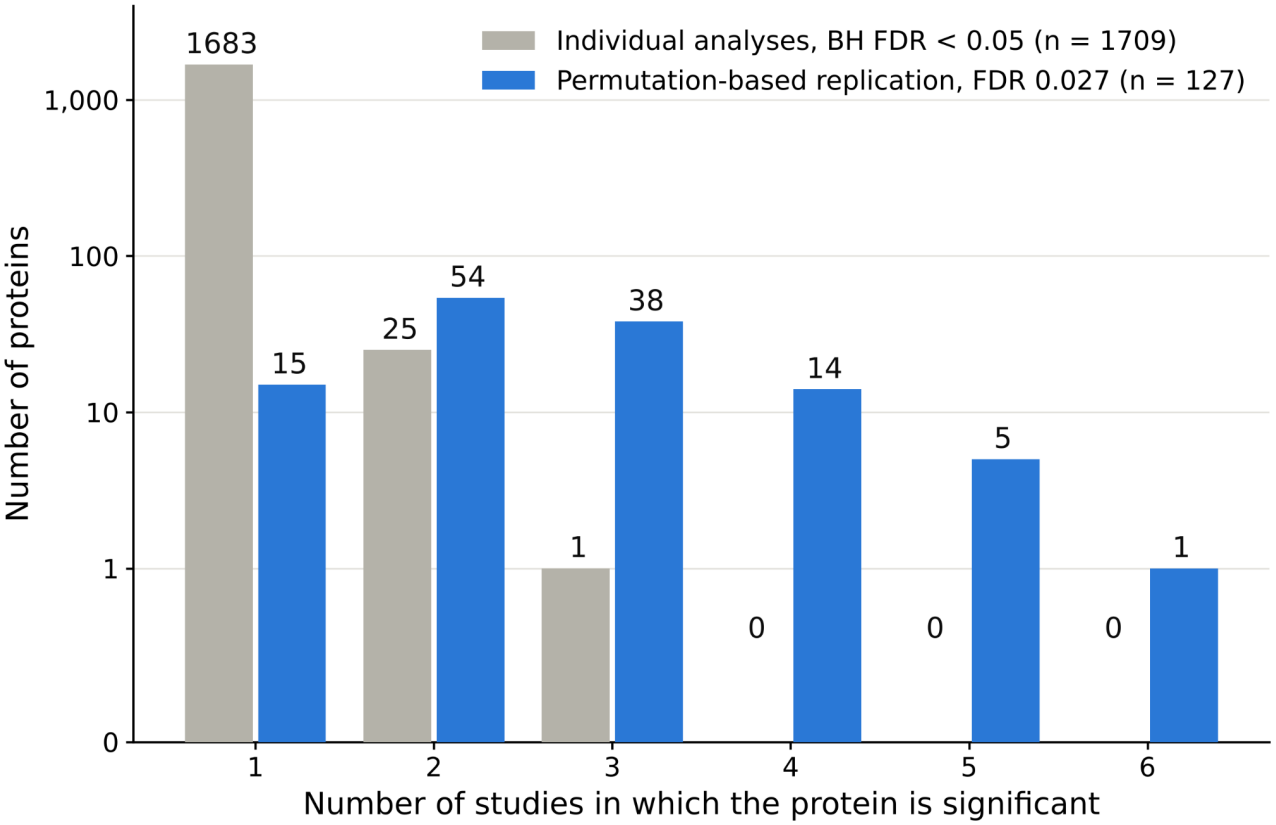
Number of studies supporting each protein. Grey, proteins significant at BH FDR ≤ 0.05 in individual analyses (1,709), by the number of studies in which they are significant in the same direction. Blue, the 127 permutation-replicated proteins, by the number of studies in which any stratum reaches p < 0.05 in the consensus direction. Log scale.

**Figure 3.**
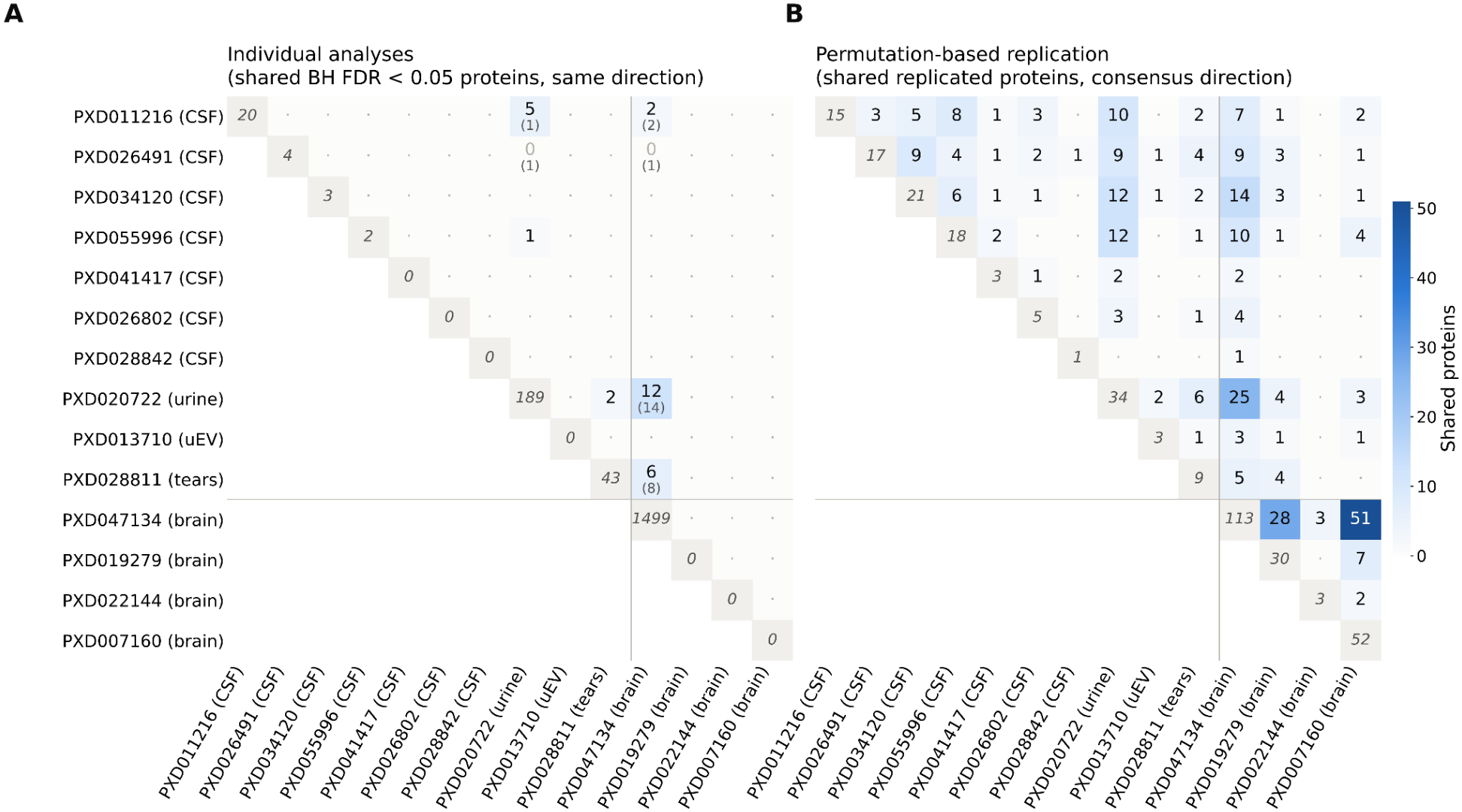
Pairwise concordance between PD vs CTL studies. (A) Individual analyses: number of proteins significant at Benjamini–Hochberg FDR ≤ 0.05 in both studies with the same direction; opposite-direction overlaps in brackets; diagonal, FDR-significant proteins per study. (B) Permutation-based replication: number of the 127 replicated proteins (p < 0.05 in at least 4 strata in the same direction, empirical FDR 0.027) reaching p < 0.05 in the consensus direction in both studies; diagonal, replicated proteins hit in that study. Lines separate fluid and brain studies.

### DART reveals broader cross-study concordance than intersectional comparisons

We next used DART to test whether proteins changed in the same direction across multiple strata more often than expected by chance. This replication-aware analysis revealed substantially greater concordance than study-level significance testing (Figure 3). Requiring directional concordance across at least three strata yielded an empirical FDR of 0.065, whereas a threshold of four strata identified 127 proteins compared with 3.5 expected under permutation (FDR = 0.027), making *k* = 4 the minimum threshold meeting FDR ≤ 0.05 (Supplementary Figure 2). Because individual studies can contribute multiple strata, these 127 replicated proteins (*p* < 0.05 in the same direction in ≥ 4 strata) spanned varying numbers of independent studies (Figure 2): 54 were supported by two studies, 38 by three, and 20 by four or more. The remaining 15 were replicated only across brain regions within the PXD047134 study, illustrating that replication across strata does not necessarily represent replication in independent cohorts. After collapsing strata derived from the same donors to prevent inflation, 31 of the 127 proteins remained supported by at least four independent strata, 27 by three, and 54 by two (Supplementary Table S1).

We also ran DART separately for the 15 fluid and 9 brain strata, each with its own permutation null; in these analyses the direction of change had to be consistent only within a compartment. This stratification may be relevant because a protein in tissue and body fluids can change in opposite directions, for example when a protein is released from affected tissue or lost from it, so requiring one direction across compartments could miss real effects. Fluids reached FDR ≤ 0.05 with 18 proteins replicated in at least 4 strata (empirical FDR = 0.020), and brain with 295 proteins replicated in at least 3 strata (FDR = 0.041; Table 2, Supplementary Figure 2).

**Table 2.**
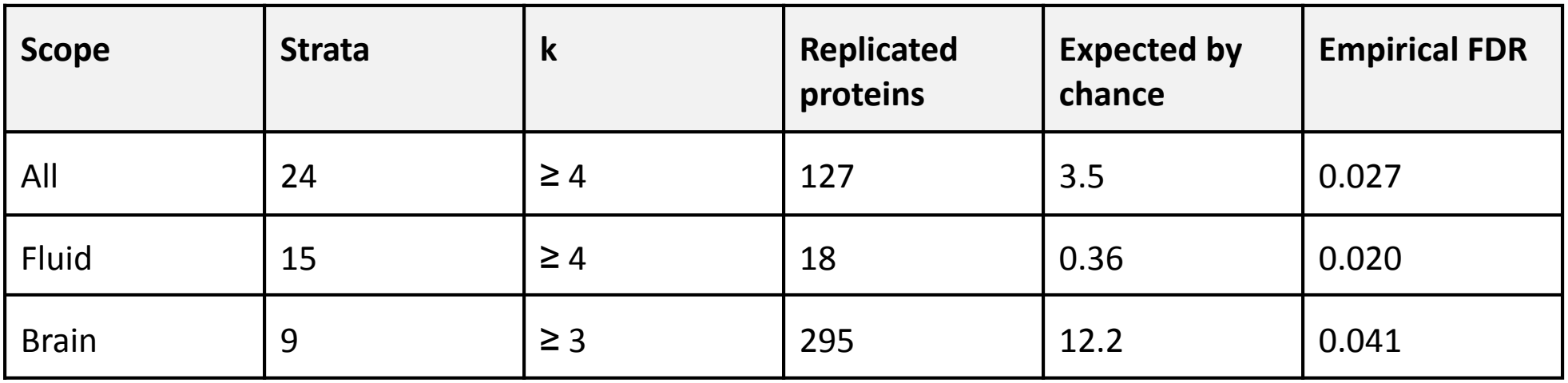
Smallest replication threshold reaching empirical FDR ≤ 0.05 (directional analysis).

At the study level, 39 of the 127 replicated proteins did not reach FDR ≤ 0.05 in any study, 78 were significant in exactly one study, and 10 were significant in at least two studies (Figure 4). Thus, most proteins identified by DART were either not significant in any individual analysis or were significant in only one, despite showing directionally consistent evidence across strata. At the study-pair level, 59 of 91 possible pairs shared at least one replicated protein, compared with only 6 pairs sharing a protein that was significant in both studies and changed in the same direction in the individual analyses. Concordance was particularly evident among related sample types. The four CSF datasets (PXD011216, PXD026491, PXD034120, and PXD055996) shared 3–9 replicated proteins per pair, while the PXD020722 urine dataset shared 9–12 replicated proteins with each CSF dataset. The two larger brain datasets, PXD047134 and PXD007160, shared 51 replicated proteins. At the stratum level, overlap was largest between PXD047134 brain regions from the same donors (19–51 replicated proteins per pair) and smaller between PXD047134 regions and the independent brain strata (1–33 per pair; Supplementary Figure 3).

**Figure 4.**
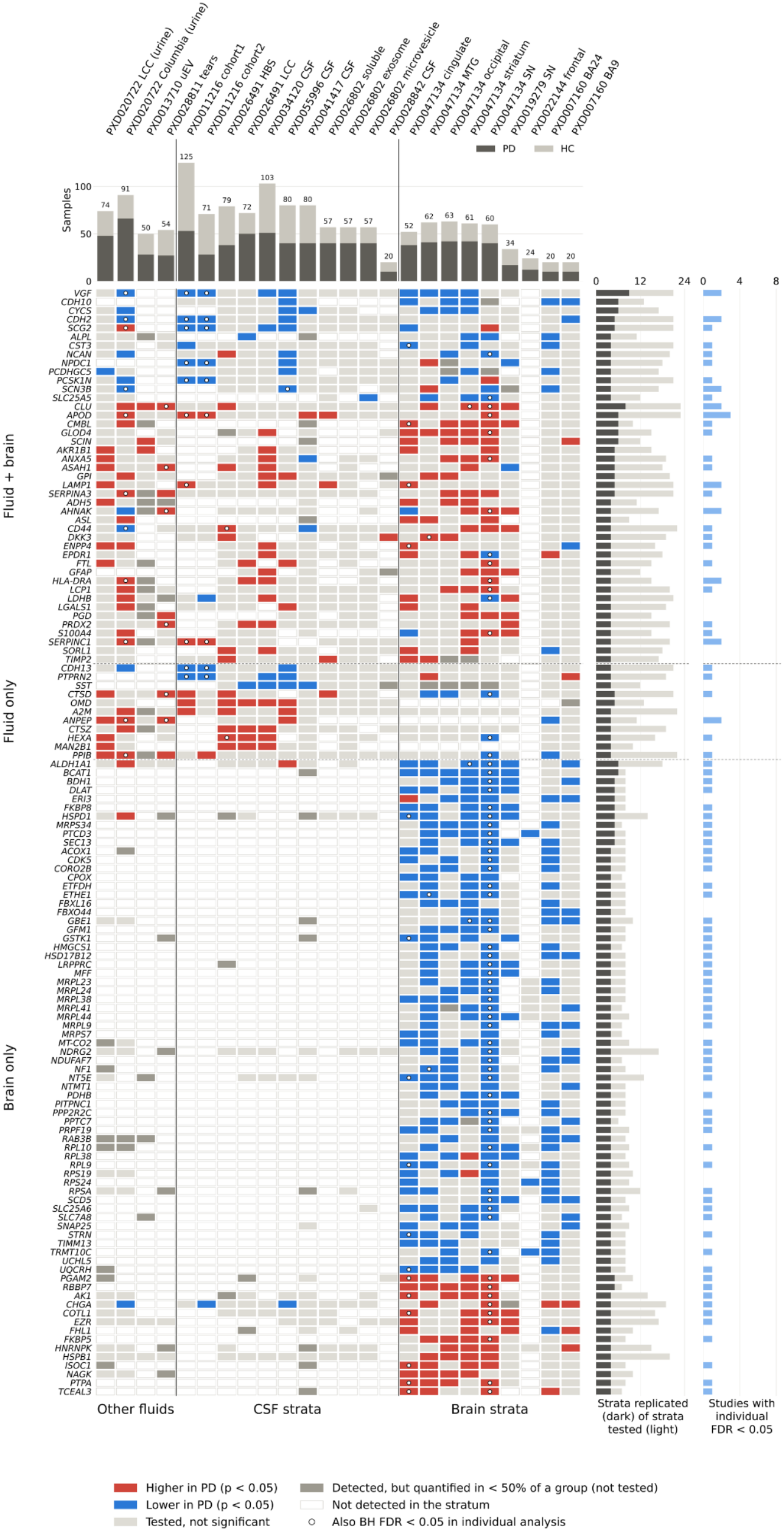
Per-stratum direction of the 127 replicated proteins. Red, higher in PD; blue, lower in PD (p < 0.05); grey, not significant or not quantified. Ringed dots mark cells also significant at BH FDR ≤ 0.05 in the individual analysis of that dataset or region. Side bars: strata replicated in the permutation analysis, and studies with an individual FDR-significant result in the same direction. Proteins are grouped by whether they replicate in fluid and brain, fluid only, or brain only.

### A concordant PD signature in fluids and brain

We grouped the 15 cerebrospinal fluid, urine, urinary extracellular vesicle, and tear strata as fluids and the nine post-mortem tissue strata as brain (Table 1). Of the 127 replicated proteins, 43 reached p < 0.05 in the consensus direction in at least one fluid and one brain stratum, 11 were supported only by fluids, and 73 only by brain (Figure 4; Supplementary Table S1).

#### Shared fluid and brain signature

Of the 43 proteins that reached p < 0.05 in the consensus direction in at least one fluid and at least one brain stratum, 15 did so in at least two strata of each compartment. VGF showed particularly broad concordance, with lower abundance in PD across nine strata spanning five datasets: CSF from both PXD011216 cohorts, PXD034120 and PXD055996; urine from the PXD020722 Columbia cohort; and four PXD047134 brain regions (cingulate gyrus, middle temporal gyrus, occipital cortex and striatum). Among the 15, CYCS was also lower in PD (three fluid and three brain strata), and CLU and SERPINA3 were higher (four and four, and two and three, respectively). Other proteins changed in the same direction in both compartments, but one compartment rested on a single stratum. SCG2, PCSK1N, and CDH2 were lower in PD mainly in fluids, and CDH10 mainly in brain. APOD, ASAH1, and LAMP1 were higher mainly in fluids, and GFAP, CD44, and SCIN mainly in brain. SCG2, PCSK1N, ASAH1, and CD44 also reached p < 0.05 in the opposite direction in one or two strata. These changes are in line with lower levels of dense-core vesicle and neuropeptide proteins (VGF, SCG2, PCSK1N) and higher levels of proteins linked to lysosomal function and glial responses (CLU, SERPINA3, LAMP1, GFAP). However, proteins supported by a single stratum in one compartment should be regarded as tentative cross-compartment markers.

#### Fluid signature

A fluid-localized signature was derived by applying DART solely to the 15 fluid strata, identifying 18 proteins changing in the same direction in at least four strata (empirical FDR = 0.020; 12 higher and 6 lower in PD). All 18 were also among the 127 proteins replicated across all 24 strata: 11 had no brain support, whereas seven also reached p < 0.05 in at least one brain stratum (VGF and CLU in at least two). The 12 proteins elevated in PD comprised CTSD, HEXA, CTSZ, MAN2B1, ASAH1, LAMP1, CLU, APOD, OMD, A2M, ANPEP, and PPIB, while the six lower-abundance proteins were VGF, SCG2, SST, PTPRN2, CDH2, and CDH13. Pathway enrichment of the 12 proteins increased in PD confirmed strong lysosomal over-representation, with eight of the 12 upregulated proteins mapping to the enriched lysosomal term (9.5-fold GO enrichment, FDR = 3 × 10^−5^; KEGG lysosome FDR = 2 × 10^−4^; Figure 5A), alongside extracellular-matrix and stress/lipid-associated proteins such as OMD, A2M, ANPEP, PPIB, CLU, and APOD. Among the six decreased proteins—including dense-core vesicle and neurosecretory factors (VGF, SCG2, SST, PTPRN2) and cadherins (CDH2, CDH13)—no pathway reached FDR ≤ 0.05 (Figure 5B).

**Figure 5.**
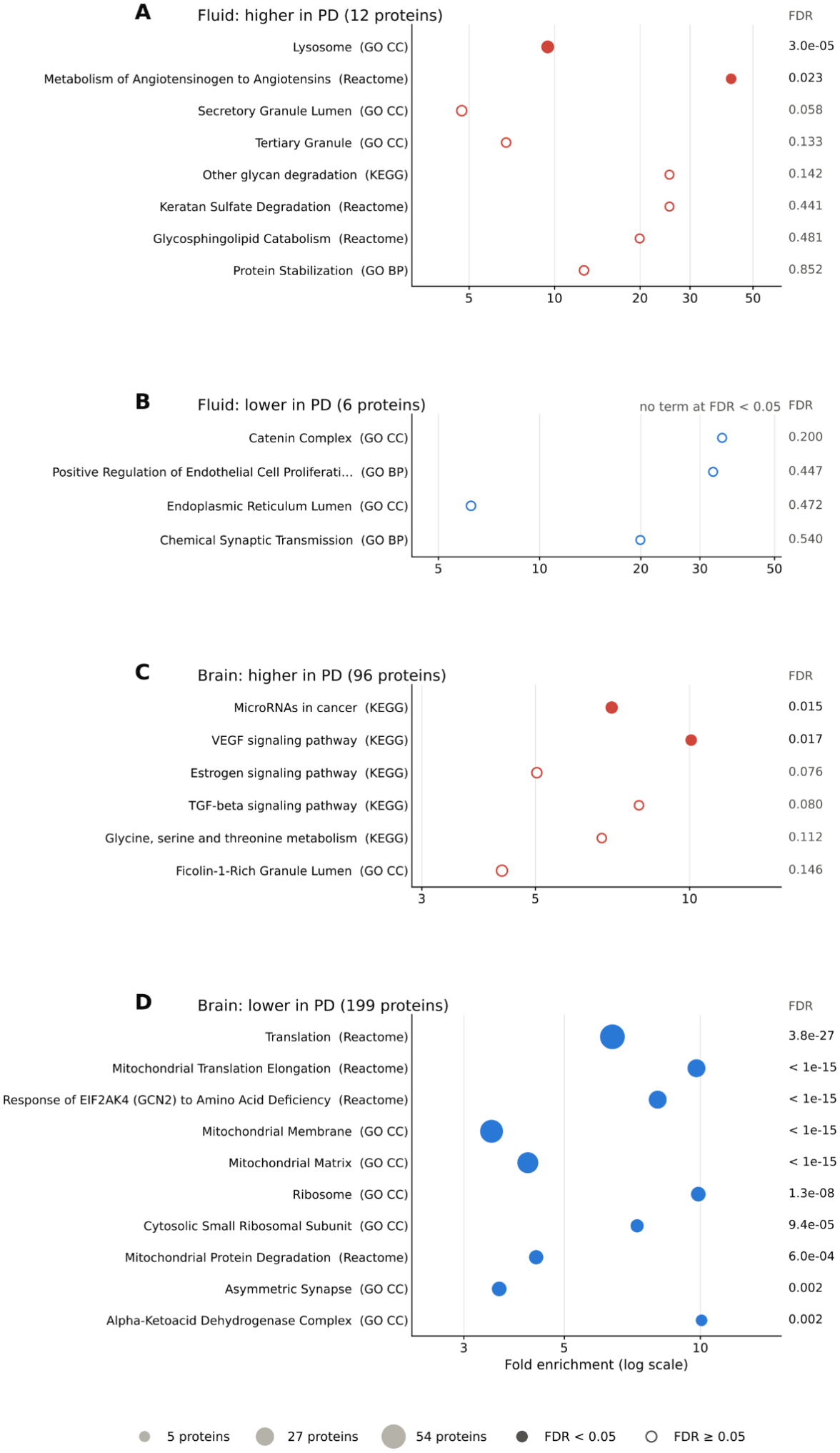
Pathway enrichment of replicated proteins in fluid and brain. Over-representation analysis (one-sided hypergeometric test, Benjamini–Hochberg FDR within each library and direction) of proteins replicated in the same direction in at least 4 of 15 fluid strata (A, B; 12 higher and 6 lower in PD) or at least 3 of 9 brain strata (C, D; 96 higher and 199 lower in PD). Backgrounds were proteins tested in at least 4 fluid or at least 3 brain strata (1,675 and 5,605 proteins). Libraries: GO Biological Process 2025, GO Cellular Component 2025,^48^ Reactome 2024^49^ and KEGG 2021^50^ (Enrichr)^51^. Terms are ranked by FDR, and near-duplicates (gene-set Jaccard ≥ 0.5 with a better-ranked term) are omitted. Dot size, number of replicated proteins in the term; filled, FDR ≤ 0.05; FDR is shown at right.

#### Brain signature

Brain-localized changes were similarly derived by using DART on the 9 brain strata. Brain changes were dominated by lower abundance of mitochondrial translation proteins in PD, including MRPL9, MRPS34, GFM1, and LRPPRC, and energy-metabolism proteins, including PDHB, DLAT, ETFDH, ACOX1, ALDH1A1, and GBE1. The synaptic proteins SNAP25 and RAB3B were also lower in PD, whereas PGAM2, AK1, HSPB1, FKBP5, CHGA, and EZR were higher. Although these strata include five regions from the same PXD047134 donors, 14 of the 18 proteins named above were also supported by independent strata from PXD007160 and PXD019279. Two of them changed in opposite directions in brain and fluids: CHGA was higher in brain but lower in CSF (PXD011216 cohort 2 and PXD055996) and urine (PXD020722), and ALDH1A1 was lower in brain but higher in CSF (PXD055996) and urine (PXD020722), consistent with compartment-specific changes. Pathway analysis of the 295 proteins replicated in at least three brain strata supported enrichment of translation (54 proteins; 6.4-fold, FDR = 4 × 10^−27^), including mitochondrial translation elongation (24 proteins; 9.8-fold, FDR < 10^−15^), as well as respiratory electron transport, dehydrogenase complexes, and branched-chain amino-acid degradation (Figure 5D). Because these measurements come from bulk brain tissue, shifts such as lower neuronal/mitochondrial proteins (e.g., ALDH1A1, SNAP25, RAB3B) or higher glial/stress markers may partly reflect altered cellular composition—such as dopaminergic neuron loss and gliosis—rather than per-cell abundance changes.

Among the 96 proteins increased in PD, only KEGG microRNAs in cancer and VEGF signaling reached FDR ≤ 0.05 (Figure 5C). Both were largely driven by MAP2K1, MAPK1, and MAPK3 and therefore do not represent independent pathway signals. Because multiple brain regions came from the same donors and proteins within large complexes may change together, enrichment significance should be interpreted cautiously; the identities and directions of the enriched processes are more informative than their exact p-values.

#### Combined versus compartment-localized analyses

The combined and compartment-localized DART analyses overlap but answer different questions. The 18 proteins identified in the fluids-only analysis, and 95 of the 295 identified in brain, were among the 127 proteins replicated across all strata. Seventeen of the 127 reached neither compartment-specific threshold. These proteins, including AKR1B1, GPI, DKK3, LGALS1, NCAN, PCDHGC5 and SCN3B, changed in the same direction in two or three fluid strata and one or two brain strata, so they were detectable only when evidence from both compartments was combined. Conversely, 200 brain proteins were replicated only in the brain analysis, which uses a lower threshold (three of nine strata) and does not require support from fluids. The compartment-specific analyses also allow a protein to change in opposite directions in tissue and fluids. CTSD, for example, was replicated as higher in fluids and lower in brain, whereas the combined analysis reports it in a single consensus direction with three opposing strata. The combined analysis therefore suits proteins that change consistently across tissue and body fluids, such as candidate biomarkers that reflect brain pathology^32^. The compartment-specific analyses suit questions confined to one compartment, such as fluid biomarker discovery or brain disease mechanisms, and they keep compartment-specific directions. In summary, the different approaches complement one another.

#### Directional consistency across sample types

DART requires a protein to change in the same direction in at least four strata, but it does not exclude proteins that change in the opposite direction in other strata. Nine of the 127 proteins had two or more strata in the opposite direction (Supplementary Table S1).

Examples included CHGA (higher in four brain strata but lower in two CSF strata and Columbia urine), ALDH1A1 (lower in six brain strata but higher in two fluid strata), CTSD (higher in five fluid strata but lower in three PXD047134 brain regions), and SCG2 (lower in five strata but higher in Columbia urine and PXD047134 substantia nigra). These exceptions show that replication across sample types does not imply uniform directionality. The opposing fluid and brain patterns of CHGA, CTSD and ALDH1A1 may reflect differences between extracellular and tissue-level abundance. Although the underlying mechanisms for these specific proteins remain unknown, there is strong precedent for opposite directionality in brain versus blood, such as amyloid beta 1-42 peptide in Alzheimer’s Disease^33,34^ and other proteins in PD.

#### Medication and genotype

In PXD026491, the only dataset with per-participant levodopa-equivalent daily dose (LEDD), adjusting for LEDD left PD–CTL effect estimates largely unchanged (80 PD with recorded LEDD and 63 CTL; r = 0.81, slope 1.08 across 1,212 proteins; Supplementary Figure 1A). All 130 proteins with p < 0.05 kept their direction after adjustment (median ratio of adjusted to unadjusted effect 0.99), and 95% kept it in the 13 PD participants untreated at sampling (median ratio 1.02). FDR-significant proteins fell from four to one after adjustment and to none in the untreated subgroup (Supplementary Figure 1D), consistent with the loss of power expected when dose and diagnosis are correlated. Excluding LRRK2 and GBA1 variant carriers from PD left the number of nominally significant proteins similar in PXD026491 HBS (152 vs 159) and LCC CSF (95 vs 90) and in PXD020722 LCC urine (193 vs 150). In PXD020722 Columbia urine, where 38 of 66 PD participants were carriers, it removed all 189 FDR-significant proteins.

## Discussion

Proteomic studies of PD, like molecular studies across many therapeutic areas and data types, often report discordant features distinguishing health from disease. Our results demonstrate that some of this discordance reflects how findings are analyzed and compared, rather than necessarily indicating that the underlying biology differs across studies. Conventional comparisons of thresholded hit lists treat a protein that fails to reach significance in one study as a failure to replicate. Yet, in studies with tens of participants per group, a modest but consistent effect may pass a stringent study-level threshold in some cohorts and not others. Intersecting significant-protein lists can therefore underestimate cross-study concordance. By evaluating directional consistency against a permutation null that preserves dataset-specific sample sizes, missingness, covariates, platforms, and donor structures, DART identified 127 proteins replicating across at least four of 24 strata, prioritizing recurring associations across heterogeneous analyses without requiring cross-platform intensity harmonization or equal effect sizes. These hits demonstrated clear compartment-specific biological coherence: biofluids exhibited lower granin-related proteins (VGF, SCG2, PCSK1N, PTPRN2, SST)^5^ and elevated lysosomal proteins (CTSD, ASAH1, LAMP1, HEXA, CTSZ, MAN2B1) consistent with *GBA1*- and *LRRK2*-linked dysfunction,^35^ whereas brain tissue showed reduced ALDH1A1^36^ and mitochondrial ribosomal and respiratory-chain proteins reflecting mitochondrial deficits and dopaminergic neuron loss^37^—patterns that support biological relevance without establishing disease specificity or causality. Carriers of GBA1 and LRRK2 variants made up a large share of PD participants in some cohorts (about half in PXD047134 and 38 of 66 in the PXD020722 Columbia cohort), so the lysosomal and brain signatures may partly reflect genetic rather than idiopathic PD.

DART addresses a long-standing problem: gaining confidence in observations that are consistent across several studies but too weak to reach significance in any single, underpowered study. It builds on established replicability and p-value-combination methods. Counting the studies in which a feature is significant underlies vote counting^38^ and the r-th ordered p-value (rOP), which tests whether a feature is significant in at least r of n studies,^39^ and partial conjunction and replicability analyses address a closely related question.^40,41^ Fisher’s and Stouffer’s methods, the adaptively weighted Fisher statistic^42–44^ and rank products^45^ likewise need only per-study results rather than harmonized intensities. DART differs from these approaches in three respects: it counts a stratum only when the change is in the consensus direction; it estimates the FDR empirically by permuting disease labels, with donor-level shuffles shared across strata from the same donors, so it does not assume that strata are independent; and it accepts any per-stratum model, including count models, because only each stratum’s p-values and effect directions enter the count. Conventional effect-size meta-analysis is another established approach,^12^ but applying it across heterogeneous proteomics datasets is often constrained by differences in biospecimen matrices, acquisition platforms, quantification scales, and missingness patterns, which complicate variance weighting and require assuming comparable effect magnitudes across disparate experimental designs. Multi-Omics Factor Analysis (MOFA)^46^ and related latent-factor integration methods are tailored to multi-modal datasets, yet they typically rely on shared sample sets or cross-cohort feature-level harmonization and focus on unsupervised variance decomposition rather than testing directional reproducibility across independent case-control cohorts. In contrast, DART readily adapts to comparisons across independent studies, diverse platforms and lab workflows, and multi-modal data. Notably, multiple studies analyzed herein did not report any significant features after multiple testing corrections, but contributed useful signals within the DART framework.

Beyond the proteomics-focused analysis in this study, the DART framework is readily extensible to other data types in which features can be tested within studies and their direction of association compared across datasets. The primary requirements for multi-modal analysis are that the features can be readily linked across data types, and that feature-level tests and direction of effect are defined within each modality. For example, transcriptomics is a well established modality where statistical methods are mature and gene-protein relationships are relatively straightforward, making transcriptomics-proteomics an obvious pairing. Such applications could help identify associations that recur across modalities or study designs without requiring measurements to be directly harmonized.

Several limitations qualify these findings. With regard to the PD-specific findings, brain evidence was dominated by PXD047134, which contributed five brain strata from the same donors; donor-level permutation accounts for this dependence, but cross-region support is weaker than replication in independent cohorts. Medication effects could not be separated from disease outside PXD026491 (see Medication and genotype). In that dataset, dose adjustment left effect estimates largely unchanged, but the zero-dose subgroup was small, so medication-related effects cannot be excluded. Genotype composition also differed across cohorts: excluding variant carriers had little effect on several analyses but removed all 189 FDR-significant proteins in the PXD020722 Columbia urine cohort, where carriers made up a large fraction of PD participants (38 of 66). Covariate availability and balance were uneven—nine of 24 strata lacked linkable age data, seven had no covariates included, and age or study centre differed substantially between groups in specific cohorts (up to 10.6 years mean age difference in PXD020722 LCC; 34 PD versus 6 controls at centre 7 in PXD026491 LCC)—leaving potential residual confounding; group definitions also varied across datasets. Because permuting diagnosis labels also breaks their link with any unmeasured confounder, a confounder associated with diagnosis in several studies raises the observed counts but not the permuted ones, and can therefore appear as replication. Given the above, it will be important to continue to revisit these analyses as additional data become available^47^ that could help separate disease from other effects.

More generally, in its current implementation, DART also requires a consistent direction of change within each analysis. Because a protein can change in opposite directions in tissue and body fluids, as amyloid-β42 does in Alzheimer’s disease (accumulating in brain plaques while decreasing in CSF and plasma)^33,34^, the analysis across all strata could miss such proteins; the separate fluid and brain analyses only partly address this, and would not work in situations where a single tissue and single fluid dataset are available. In addition, we analyzed processed matrices rather than reprocessing raw files, used a per-stratum (p < 0.05) threshold, and did not estimate pooled effect sizes. Raw-data reprocessing and effect-size meta-analysis within comparable platforms could complement DART by further improving standardization across studies, which could improve the quantification of the magnitude and variability of replicated associations.

In summary, DART provides a replication-aware complement to study-level significance testing and reveals cross-study proteomic associations that are obscured by conventional hit-list comparisons. Independent-cohort validation and analyses that better account for medication, genotype, and other sources of confounding will be important for determining which associations generalize and whether they can support biomarker development or mechanistic studies.

## Data availability

All datasets are public in PRIDE^13^ under the accessions in Table 1 and were analyzed from the processed matrices catalogued in the Tesorai Trove. Per-stratum permutation results (signed p < 0.05 indicators for the observed data and 500 permutations, bit-packed per protein) are stored as Tesorai table artifacts and can be shared on request.

## Supplementary Figures

**Supplementary Figure 1:**
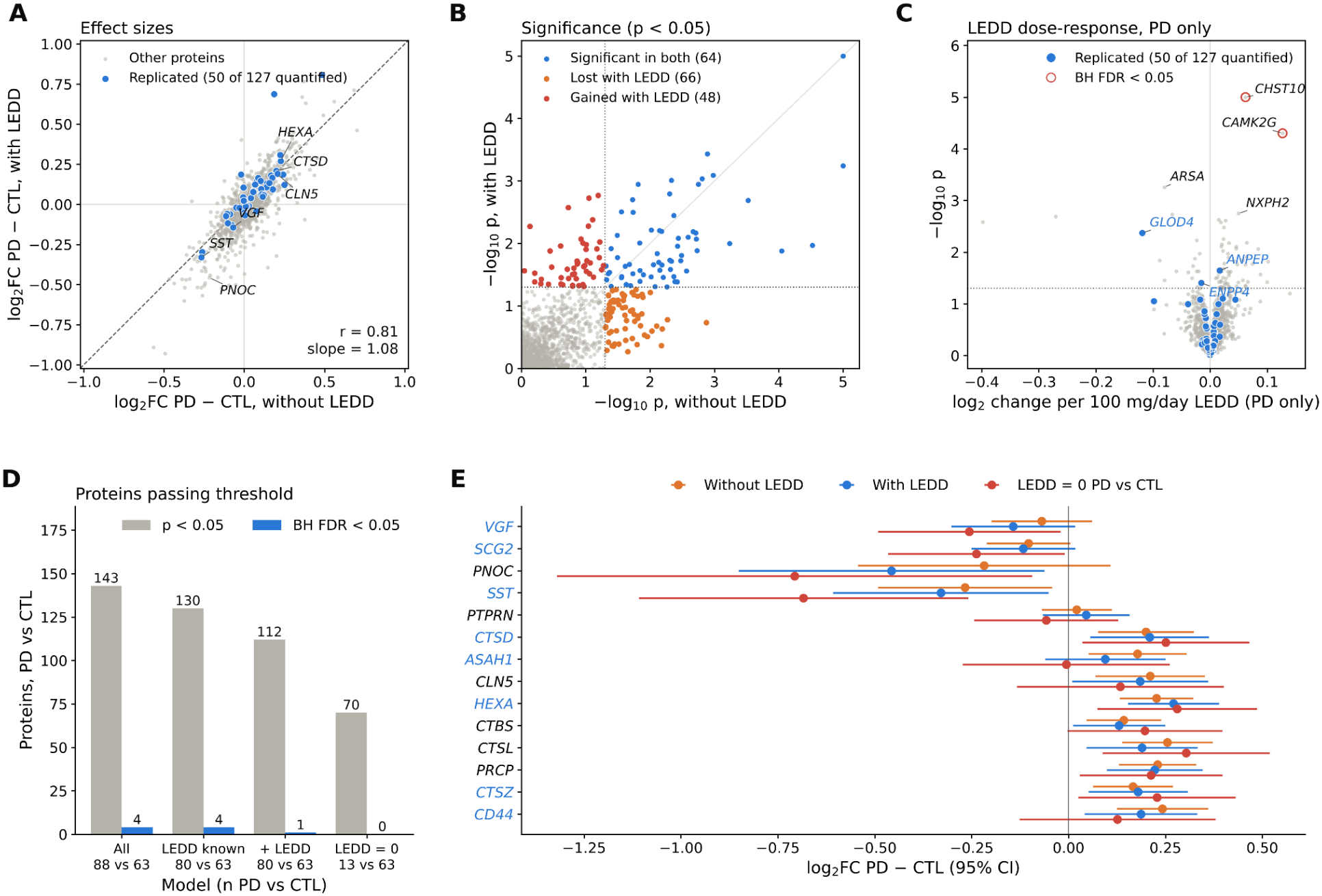
In PXD026491, adjusting for dopaminergic medication leaves PD vs CTL effect sizes largely unchanged in CSF. Cerebrospinal fluid proteomes of the HBS and LCC cohorts were analyzed together, with site (HBS or LCC study centre) as a covariate. Each protein was fitted with limma (empirical Bayes moderation, Benjamini–Hochberg FDR within each model). All models were adjusted for age and sex. Medication was the levodopa-equivalent daily dose (LEDD, mg/day) from the authors’ supplementary demographic tables, set to 0 for controls. The models were: • without LEDD: PD vs CTL in the 80 PD with recorded LEDD and 63 CTL; • with LEDD: the same samples, adding LEDD per 100 mg/day, so the PD term estimates PD at zero dose vs CTL; • LEDD = 0: the 13 PD with no dopaminergic treatment at sampling vs the same 63 CTL; • dose-response: within PD only, protein abundance vs LEDD. (A) log2 fold change (PD − CTL) without vs with LEDD for 1,212 proteins. The dashed line marks identity, and the slope is a least-squares fit. Blue points are the 50 of the 127 cross-study proteins (Figure 4) quantified in this study. (B) −log10 p without vs with LEDD; dotted lines mark p = 0.05. Proteins are colored by whether they are significant in both models, lose significance with LEDD, or gain it. (C) Change in abundance per 100 mg/day LEDD among PD (n = 80) for 1,368 proteins. Labelled are the four with the lowest p and the replicated proteins with p < 0.05. Two proteins reached BH FDR ≤ 0.05 (CHST10, CAMK2G). (D) Number of proteins at p < 0.05 and BH FDR ≤ 0.05 for the PD term of each model, with n PD vs CTL. “All” is the analysis of all 88 PD and 63 CTL, as in Figures 2–4. (E) log2 fold change (PD − CTL) with 95% confidence intervals (±1.96 × moderated SE) for neurosecretory and lysosomal proteins and CD44. Names in blue are among the 127 significant proteins. PD, Parkinson’s disease; CTL, controls; HBS, Harvard Biomarker Study; LCC, LRRK2 Cohort Consortium.

**Supplementary Figure 2.**
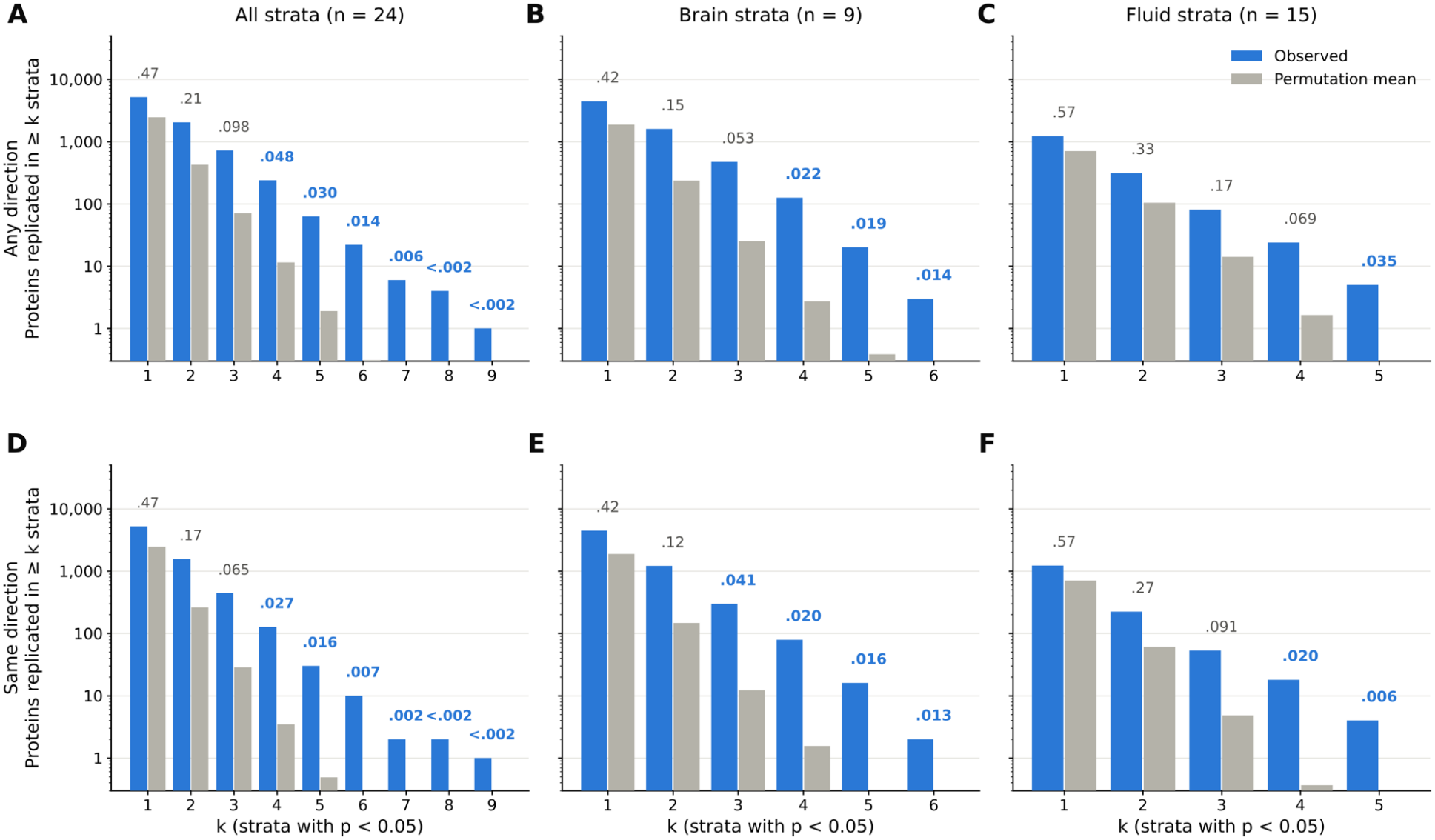
Observed versus permutation-null replication. For each k, the number of proteins reaching p < 0.05 in at least k strata (blue) and the mean over 500 within-stratum label permutations (grey). Columns: all 24 strata (A, D), the 9 brain strata (B, E) and the 15 fluid strata (C, F). Top row (A–C): direction-agnostic; bottom row (D–F): same direction required. Numbers above bars give the empirical FDR; FDR ≤ .05 is shown in bold blue. Log y axis.

**Supplementary Figure 3.**
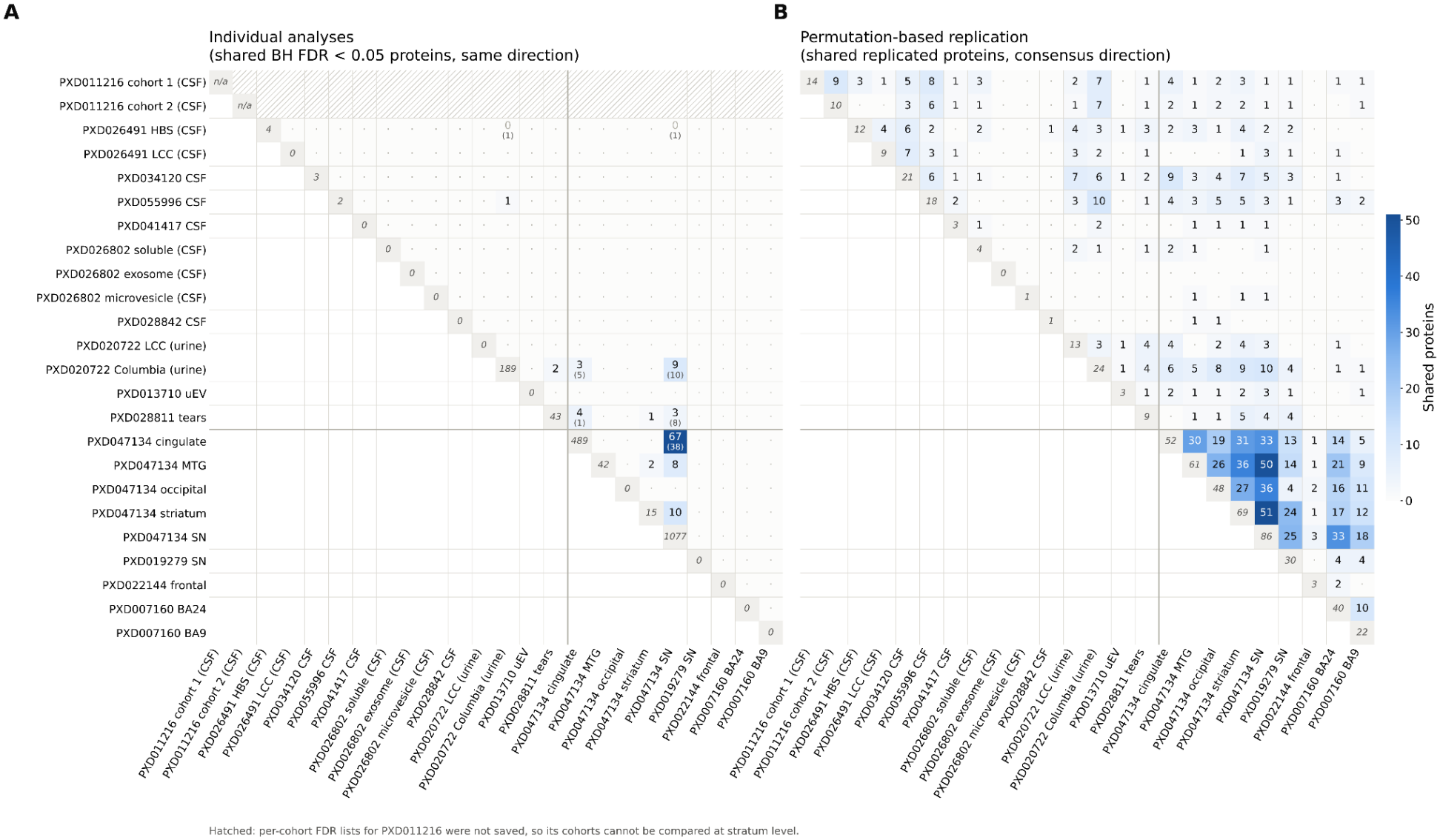
Pairwise concordance between the 24 strata. (A) Individual analyses: number of proteins significant at Benjamini–Hochberg FDR ≤ 0.05 in both strata with the same direction; opposite-direction overlaps in brackets; diagonal, FDR-significant proteins per stratum. PXD011216 cohorts are hatched because cohort-level FDR lists were not available. (B) Permutation-based replication: number of the 127 replicated proteins reaching p < 0.05 in the consensus direction in both strata; diagonal, replicated proteins supported by each stratum. Thin lines separate datasets; thick lines separate fluid and brain strata.

**Supplementary Figure 4.**
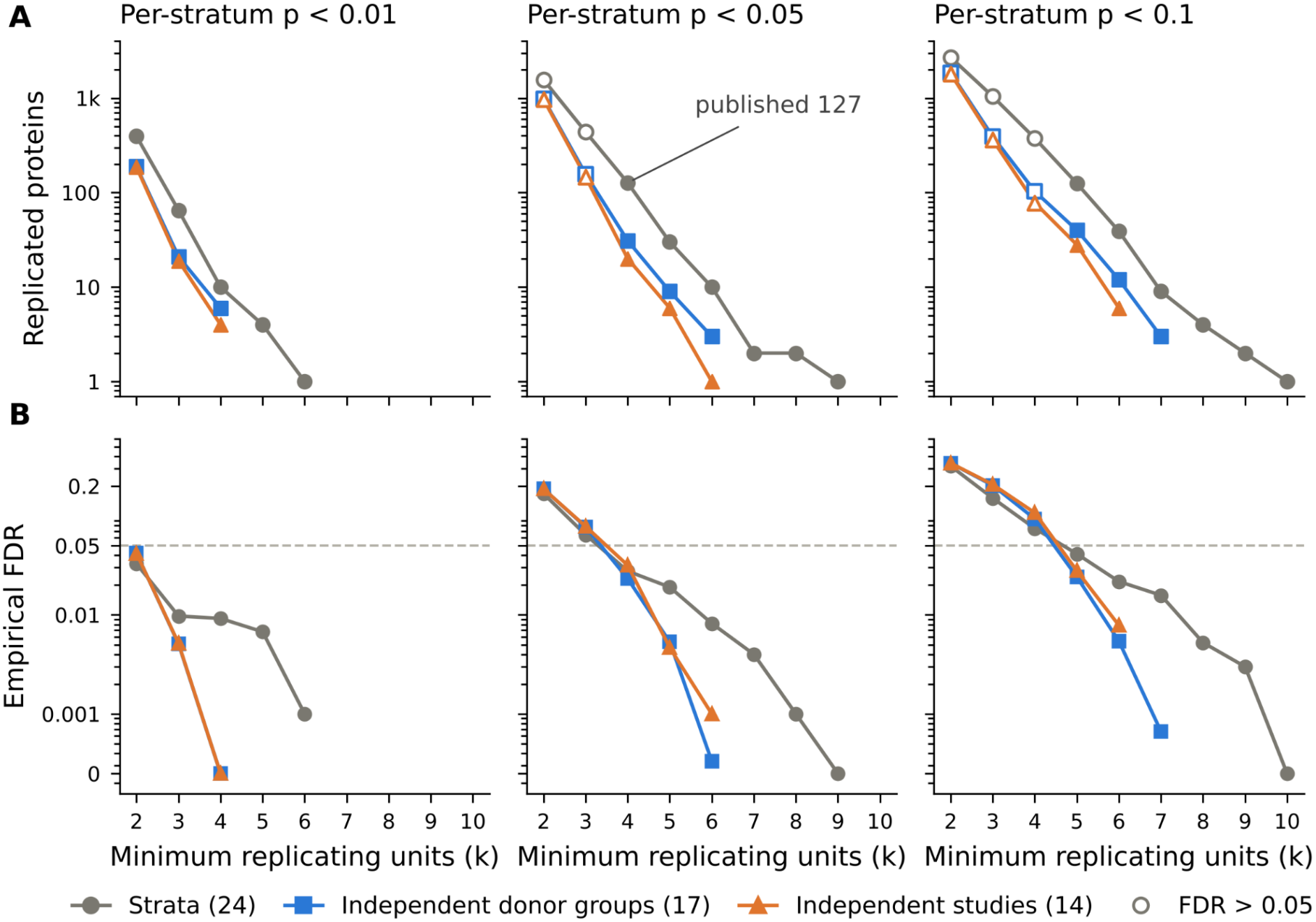
Sensitivity of DART to the per-stratum threshold, the choice of k and the definition of independent replication. All 24 strata were reanalyzed with 1,000 label permutations (same models and donor-level shuffles as the main analysis) at per-stratum thresholds of p < 0.01, 0.05 and 0.10 (columns). Replication was counted over strata (grey), over independent donor groups, in which strata from the same donors count once (blue; 17 groups), or over studies (orange; 14 studies). (A) Number of proteins changing in the same direction in at least k units; open markers, empirical FDR > 0.05. (B) Empirical FDR; dashed line, 0.05; an FDR of 0 (no permuted protein reached k) is drawn at the axis floor. Repeating the analysis with 1,000 permutations reproduced the main result (127 proteins at k ≥ 4, FDR 0.028). Counting only independent donor groups or studies gave smaller sets that were all contained in the 127 (k ≥ 4: 31 proteins, FDR 0.023, and 20 proteins, FDR 0.032, respectively). With per-stratum thresholds of p < 0.01 and p < 0.10, the smallest k meeting FDR ≤ 0.05 was 2 (395 proteins, 80 of the 127) and 5 (125 proteins, 67 of the 127), respectively. Stricter thresholds trade fewer replicating strata for stronger per-stratum evidence, so the selected sets overlap but are not identical. Because k was selected as the smallest value with empirical FDR ≤ 0.05 after examining a few candidate values, the reported FDR is conditional on that choice; set size and FDR change smoothly across k, thresholds and definitions of independent replication.

